# Evaluating behavioral and morphological predictors of sexual isolation across a divergence continuum of walnut-infesting Rhagoletis flies

**DOI:** 10.64898/2026.12.02.770339

**Authors:** Sophia C. Anner, Isabella S. S. Bastien, Brianna Neubacher, Jenna L. B. Kirk, Zelie L. Anner, Alycia C. R. Lackey

## Abstract

Understanding how phenotypic divergence translates into reproductive isolation is a central challenge in evolutionary biology. While sexual selection can accelerate speciation by driving divergence in mating signals, traits favored within populations do not always generate reproductive barriers between them. Resolving when and how intraspecific sexual selection translates into sexual isolation requires comparing taxa across a divergence continuum. Here, we conducted mating trials across three pairings of walnut-infesting *Rhagoletis* flies: two geographically isolated *R. juglandis* populations, *R. juglandis* and *R. completa* (more closely related species), and *R. juglandis* and *R. suavis* (more distantly related species). To test the hypothesis that traits under intraspecific sexual selection could diverge and explain sexual isolation, we evaluated how mating outcomes were influenced by body size and wing display effort within *R. juglandis* and between divergent pairings. We found that sexual isolation increased along the divergence continuum, but the extent of trait differentiation did not directly predict the strength of sexual isolation. Although wing display effort was favored by intraspecific sexual selection in *R. juglandis*, display effort did not predict sexual isolation between divergent groups. Conversely, body size was not under intraspecific sexual selection, yet size divergence exhibited a non-linear relationship with mating outcomes: only the most distantly related pairing reached a threshold where pronounced size differences predicted strong sexual isolation. Together, this work illustrates how sexual selection can be decoupled from sexual isolation: display effort drives conspecific mating success without predicting isolation, whereas trait divergence translates into reproductive barriers only when exceeding critical morphological thresholds.

## Introduction

Sexual isolation limits gene flow between populations as mating traits and preferences differentiate, and it is one of the key pre-mating barriers that constitutes overall reproductive isolation (West-Eberhard, 1983; Coyne & Orr, 2004; Dopman *et al*., 2010; Safran *et al*., 2013). When the target, strength, or direction of sexual selection differs among populations, divergent sexual traits can rapidly evolve, and, as assortative mating by population develops, sexual isolation can be one of the earliest barriers to form (West-Eberhard, 1983; Lande & Kirkpatrick, 1988; Gleason & Ritchie, 1998; Panhuis *et al*., 2001; Mendelson, 2003). However, evidence of sexual isolation does not necessarily reflect that divergent sexual selection is the causal mechanism (Coyne & Orr, 2004; Rundle & Nosil, 2005). Other mechanisms that could result in sexual isolation include ecological adaptation that acts on mating-related traits (Kozak *et al*., 2011; Servedio *et al*., 2011) or reinforcement that selects against hybrids and favors pre-mating isolation (Servedio & Noor, 2003; Abbott *et al*., 2013; Shaw & Mendelson, 2013). Determining when sexual selection translates into sexual isolation therefore requires asking whether the traits under selection within populations are also the traits that differ and limit mating between diverging populations (Seehausen, 2001; Bolnick & Kirkpatrick, 2012; Langerhans & Makowicz, 2013).

Comparative approaches that examine snapshots at different stages of divergence can reveal fundamental patterns in the speciation process, such as stronger overall reproductive isolation between populations with increased genetic distance and phenotypic differentiation (Coyne & Orr, 1989; Funk *et al*., 2006; Matute & Cooper, 2021). Ordering pairs of populations and species by their extent of divergence arranges these snapshots along a speciation continuum (Stankowski & Ravinet, 2021; Bolnick *et al*., 2023; Stankowski *et al*., 2024). By applying this comparative framework to sexual isolation, researchers can evaluate the strength of this pre-mating barrier across divergence levels and disentangle which mating traits contribute to isolation at each stage (Merrill *et al*., 2011; Safran *et al*., 2013; Martin & Mendelson, 2016; Mérot *et al*., 2017; Zhang *et al*., 2024).

Sexual isolation emerges as mating traits and preferences diverge between populations, with courtship display and body size often playing key roles in both sexual selection and isolation (Andersson, 1994). Courtship displays allow for the presentation of crucial information to a potential mate (Andersson, 1994; Mitoyen *et al*., 2019). Within a species, displays can indicate attractiveness or individual quality, and preferences for these displays arise due to sexual selection (Andersson & Simmons, 2006; Mitoyen *et al*., 2019; Podos & Fernández-Vargas, 2022). Courtship displays can also be an identifying feature to indicate whether the signaler is an appropriate mate and can therefore contribute to sexual isolation if the displays, and preferences for the displays, differ between diverging populations (Lande, 1981; West-Eberhard, 1983; Ptacek, 2000; Kozak *et al*., 2009; Mo *et al*., 2022). Body size is often relevant to both ecology and mating and thus can be subject to sexual selection, natural selection, or both (Bonduriansky, 2001; Clutton-Brock, 2007; Maan & Seehausen, 2011). Sexual isolation can develop rapidly when body size is both under divergent ecological selection and acts as a mating trait (i.e., magic trait; Kozak *et al*., 2011; Servedio *et al*., 2011; Head *et al*., 2013). However, size-based mating decisions vary, ranging from preferences for similarly sized mates (i.e., phenotype-matching) to directional, open-ended preferences for smaller or larger mates (Bonduriansky, 2001; Basolo, 2004; Baldauf *et al*., 2009; Conte & Schluter, 2013; Rosenthal, 2017). Yet, body size is unlikely to contribute to sexual isolation unless variation within or between populations is substantial (Okuzaki *et al*., 2010; Bolnick & Kirkpatrick, 2012). In the face of these complexities, understanding connections between sexual selection and sexual isolation requires measuring the extent of trait differentiation and preference for these traits within and between populations.

Tephritid fruit flies in the genus *Rhagoletis* offer an excellent system for evaluating how reproductive barriers accumulate across an evolutionary divergence continuum (Bush, 1966; Feder *et al*., 2014; Glover *et al*., 2018; Meyers *et al*., 2020). Distantly related pairs of species show complete or nearly complete sexual isolation (Hood *et al*., 2012), whereas recently diverged species have weak sexual isolation (Tadeo *et al*., 2013, 2018; Tadeo & Rull, 2021). Within the genus, there are six species in the *R. suavis* species complex that all use walnuts as host plants and diverged allopatrically, primarily via geographic isolation (Bush, 1966; Rull *et al*., 2013; Glover *et al*., 2018). Because shared host use minimizes ecological and temporal barriers, this group allows us to examine how sexual selection and trait divergence may contribute to sexual isolation.

Species in the *R. suavis* complex span a range of divergence times which allows us to test the extent of trait differentiation, mating preference, and sexual isolation between taxa at early and late stages of divergence. *Rhagoletis suavis* was the first species to branch off from the most recent common ancestor of all species in the complex with an estimated divergence time of 0.75 million years ago (Rull *et al*., 2013; Glover *et al*., 2018). Next, the *R. juglandis* clade branched 0.64 million years ago, and then the *R. boycei* clade 0.42 million years ago (Rull *et al*., 2013; Glover *et al*., 2018). The three remaining species (*R. completa, R. zoqui*, and *R. ramosae*) form a clade with unresolved divergence times and low rates of sexual isolation (Rull *et al*., 2012; Tadeo *et al*., 2013, 2018; Tadeo & Rull, 2021). The *R. suavis* complex has been proposed as a compelling system for testing how sexual selection contributes to speciation due to morphological variation among species, such as body size (Bush, 1966; Hood *et al*., 2012). However, such morphological traits have not yet been empirically evaluated for their relevance to sexual selection or sexual isolation. Conspicuous courtship behavior has also been observed in the *R. suavis* complex (Bush, 1966; Opp *et al*., 1996; Alonso-Pimentel *et al*., 2000), and recent research in the *Rhagoletis* genus has highlighted mutual mate choice—both males and females perform a wing display behavior that is correlated with higher copulation success (Anner *et al*., 2026b; c). Because body size varies among species and courtship display is known to be relevant to mating success, these traits could contribute to sexual isolation across species (Ptacek, 2000; Chamberlain *et al*., 2009; Langerhans & Makowicz, 2013).

Here, we evaluated how sexual isolation is influenced by trait differentiation and mating outcomes between populations and species in the *R. suavis* complex using *R. juglandis* as the focal species. At the lowest level of divergence, between geographically isolated populations of *R. juglandis*, we expected minimal sexual isolation. Between species, we hypothesized that sexual isolation would increase with divergence time. Given that *R. juglandis* and *R. completa* share a more recent common ancestor (∼0.64 mya) than *R. juglandis* and *R. suavis* (∼0.75 mya), we expected moderate sexual isolation in the former pairing and strong sexual isolation in the latter pairing (Glover *et al*., 2018; Tadeo & Rull, 2021). Alternatively, if sexual isolation accumulates non-linearly, then the strength of sexual isolation could be the same, and isolation potentially complete, between *R. juglandis* and both *R. completa* and *R. suavis*. To test the hypothesis that traits under intraspecific sexual selection could diverge and explain interspecific sexual isolation, we tested how mating outcomes were influenced by body size and wing display effort within *R. juglandis* as well as between divergent populations and species. We expected greater trait differentiation in more diverged pairings. Connecting trait divergence directly to mating success across a divergence continuum provides a crucial empirical test of how and when intraspecific sexual selection translates into sexual isolation.

## Materials and Methods

### Collection and rearing

In August 2023, we collected two populations of *R. juglandis* that infest Arizona walnuts (*Juglans major*) from Tucson, Arizona (focal population) and Portal, Arizona (geographically isolated population), one population of *R. completa* that infests Eastern black walnuts (*J. nigra*) from Lawrence, Kansas, and one population of *R. suavis* that also infests Eastern black walnuts from South Bend, Indiana. We transported these walnuts to our laboratory where we collected larvae as they emerged naturally from the fruit and placed them in Petri dishes of damp vermiculite (Lackey *et al*., 2025). We placed larvae in an incubator (Percival I36VLC9) at 22°C and a 14:10 light:dark cycle for 28 days to pupariate and then changed to 4°C and 24 hour darkness to emulate overwintering in the soil (Hood *et al*., 2012; Glover *et al*., 2018; Anner *et al*., 2026a). After four to six months, we moved pupae to an incubator set to 22°C and a 14:10 light:dark cycle to cue the end of diapause. Once adult flies began eclosing (about one month after being moved to the 22°C incubator), we collected them three times each week and placed each individual fly in a 32oz (946 mL) plastic enclosure with food and water *ad libitum*.

### Mating trials

To evaluate sexual selection and sexual isolation with *R. juglandis* as the focal species, we conducted a series of choice mating trials. To quantify within-population sexual selection, we ran trials with one female and two males from the same population of *R. juglandis* (*n* = 42 copulations in 48 trials; Fig 1C). We then tested sexual isolation with pairings that represent early to late stages of divergence. Each trial consisted of one *R. juglandis* male and female from the focal population and either an *R. juglandis* male from the geographically isolated population (*n* = 41 copulations in 57 trials; Fig 1C), an *R. completa* male (*n* = 8 copulations in 12 trials; Fig 1C), or an *R. suavis* male (*n* = 14 copulations in 20 trials; Fig 1C).

**Figure 1.**
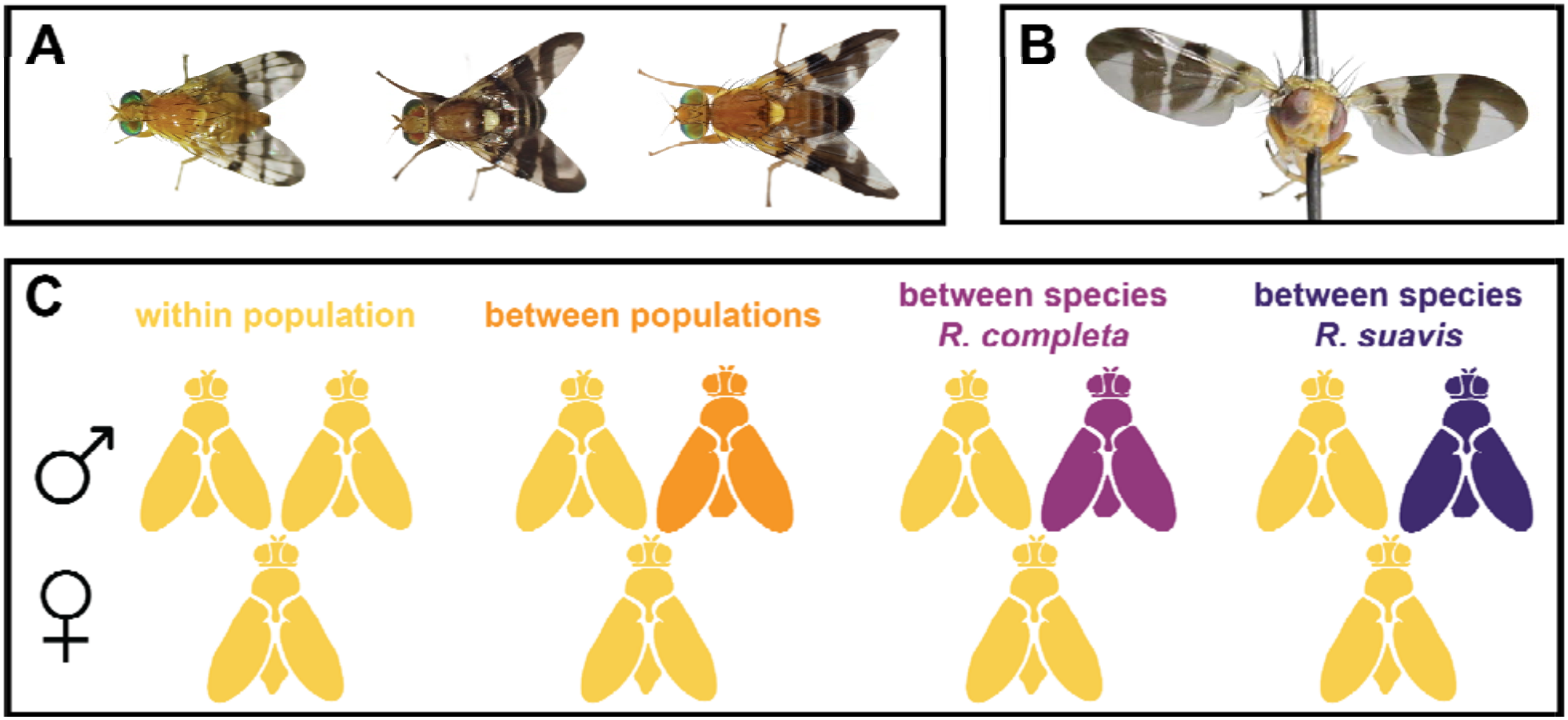
A. From left to right, photos of a female *R. juglandis*, male *R. completa*, and male *R. suavis* at rest (image credits from left to right: iNaturalist/C. Mallory, iNaturalist/Karol Jesiak, iNaturalist/Jared Adelman; licensed under <u>CC BY-NC 4.0</u>; images adapted to remove background). Male and female *R. juglandis* exhibit no differences in coloration, whereas *R.completa* and *R. suavis* exhibit color differentiation between sexes (Bush, 1966). **B** Photo of *R. completa* with wings positioned as if displaying. **C** Conceptual diagram of the four trial types. Each trial consisted of two males (top row) and one female (bottom row). Colors indicate the population or species: focal population of *R. juglandis* (yellow), the geographically isolated population of *R. juglandis* (orange), *R. completa* (magenta), and *R. suavis* (purple).

Because the sexes are morphologically similar, we marked the thorax of each adult with Testors enamel paint to facilitate differentiating between flies during trials (Lackey *et al*., 2023). We used carbon dioxide to briefly anesthetize each fly while applying a small dot of green or blue to males and yellow or silver to the females. In previous work, flies show no changes in mating preferences with these colors (ACRL; personal observation). We marked flies at least 24 hours before a mating trial to allow ample time for the effects of carbon dioxide to wear off (Anner *et al*., 2026c).

All trials took place during the day when flies are most active (Prokopy & Bush, 1973) in a room with ample natural light and consistent temperature (∼23°C). We used 3D printed white plastic mating arenas (12.7 cm width x 12.7 cm length x 5.1 cm height) with a transparent plexiglass lid, a removable divider, and a green walnut-sized plastic half-sphere as a mating stimulus (Alonso-Pimentel *et al*., 1998; Papaj, 2005). We added the female to one side of the divider and the two males to the other side of the divider. After a five-minute acclimation period, we removed the divider and began recording at 1080p with a GoPro Hero 8 camera. If copulation was successful (male mounted female for at least 10 seconds; Prokopy & Bush, 1973; Anner *et al*., 2026c), we recorded which male successfully mated and continued recording until copulation ended or after 30 minutes, whichever occurred first. If copulation was unsuccessful within 30 minutes, we stopped recording and it was counted as an unsuccessful trial. Trials that did not end in copulation were not used in subsequent analysis other than assessing copulation success. We placed flies in individual tubes immediately following the mating trial and then froze them at −20°C prior to morphological analysis. We removed the right hind leg from each fly and, using a Leica Microsystems S9I digital microscope, measured tibia length to the nearest 0.01 mm as a proxy for total body size (Yee *et al*., 2009).

### Behavioral analysis

We employed three open source software programs to analyze courtship behavior: SLEAP (Social LEAP Estimates Animal Poses v1.6.1; sleap-nn v0.3.1; Pereira *et al*., 2022), BORIS (Behavioral Observation Research Interactive Software v9.10.1; Friard & Gamba, 2016), and FERAL (Feature Extraction for Recognition of Animal Locomotion v1.0.0; Skovorodnikov *et al*., 2025). We used SLEAP to track individual fly IDs from recorded videos, then BORIS to manually annotate courtship behaviors to serve as the training base for FERAL, and finally FERAL to classify behavior in every frame of the videos, from which we derived behavioral bouts (described below). For each trial, we recorded the exact latency to copulation and copulation duration. As this experiment focused on pre-mating sexual isolation, we trimmed the videos to only include behaviors prior to copulation and only analyzed videos that ended with successful copulation.

Using SLEAP, we manually labelled 120 randomly selected frames from 29 videos with points for the head, thorax, and abdomen of each fly to establish location and direction. We trained a multi-animal top-down model with the standard settings which resulted in predicted fly body part locations on 120 new, randomly selected frames which we reviewed for accuracy. We repeated this cycle of correcting predictions and adjusting parameters several times until the model accurately predicted body part locations (median validation error 2.1 px, 85% of keypoints within 5 px of manual labels; full model parameters can be found in Supporting Information; SM1). Then, we ran all videos through this trained and validated model which provided x and y coordinates of each body part per fly for each frame. We included a tracking parameter to color-code each individual fly throughout a video, and then manually reviewed each video to ensure identity was maintained throughout.

We manually annotated each wing display bout for 36 randomly selected videos in BORIS and used the resulting output and raw videos as input for the FERAL machine learning program. To accurately estimate behaviors for each fly, we created one video per fly (three per trial) by creating a 96 by 96 pixel bounding box around the fly’s thorax (centered on a 25-frame rolling mean of the thorax position), resulting in 108 videos. We divided these videos (grouped by trial) into training (n = 78), validation (n = 15), and held-out test (n = 15) sets. FERAL (V-JEPA 2 ViT-L backbone) was trained to classify wing display at 59.94 frames per second. The model was also trained to detect four other behaviors (wing vibrate, fight, copulation attempt, and other), but analysis of these was outside the scope of this study. After running the FERAL model on all videos, we renormalized the per-frame class scores to sum to one and classified a frame as wing display when its score was at least 0.8. Wing display frames separated by gaps of 0.25 seconds or less were merged into a single bout, and bouts shorter than 0.1 seconds were removed to reduce noise. We then compared FERAL output with the manually annotated BORIS output. Frame-level precision (the fraction of frames FERAL correctly labeled as wing waving) was 62.3%, recall (the fraction of annotated wing waving frames that FERAL detected) was 85.1%, and F1 (the harmonic mean of precision and recall) was 71.9%. Full model configuration parameters can be found in the Supporting Information (SM2), and data processing steps can be found in the accompanying code. To further ensure FERAL was performing appropriately, we visually assessed accuracy by creating videos with the behavioral annotations overlaid as a label (Supporting Information; SM3).

Flies perform wing displays both facing another fly (directed) or away from the other flies in the trial (undirected). Only directed displays are relevant for courtship (Anner *et al*., 2026c). Since the model only looked at a cropped video around each fly, we needed to determine if displays were directed or undirected. Using the body coordinate data from SLEAP, we labelled a wing display as directed if any other fly was within a 45-degree cone from the head of the displaying fly as a conservative estimate of intended direction. We also identified the target of the display so that we could calculate display effort from each male towards the female and from the female towards each male. Following Anner *et al*., 2026c, we calculated display effort per fly as the time spent displaying divided by the latency to copulation.

### Statistical analysis

All statistical analyses were run in R (v 4.6.0; R Core Team, 2026). We used the *emmeans* package for post-hoc comparisons which uses the Tukey method to correct for multiple comparisons (Lenth, 2023). We checked model fit to normality by inspecting deviation of model residuals and Q-Q plot residuals with the *DHARMa* package (Hartig, 2022).

#### Sexual isolation

We calculated sexual isolation between pairings of flies using the following SI metric (Sobel & Chen, 2014): 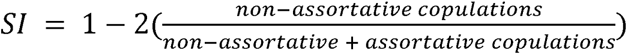. Briefly, we used the number of assortative matings (*R. juglandis* female mated with *R. juglandis* male from the same population) and the number of non-assortative matings (*R. juglandis* female mated with male from a different population or species) to calculate a single numeric value for sexual isolation for each trial type that ranges from −1 (fully non-assortative mating) to 1 (fully assortative mating; complete sexual isolation). A sexual isolation score of 0 indicates no isolation (random mating).

#### Copulation success

Though the focus of the analysis is on trials with successful copulation, we also assessed if the number of successful trials out of the total number of trials differed between trial types. We ran a generalized linear model with a binomial distribution to ask how trial outcome (successful copulation or not) differed between the four trial types. As latency to copulation and copulation duration can also be informative metrics of propensity to mate (Yeates & Wiegmann, 2005), we ran two linear models to ask how latency to copulation or copulation duration differed across the four trial types. Latency to copulation was square root transformed to meet assumptions for normality.

#### Trait variation

We evaluated how traits relevant to mating differed between populations or species for each trial type. All females were from one population of *R. juglandis*, so we focused only on male body size and display effort differentiation as well as female display effort towards each male. For each trial type, we ran three linear models to evaluate how male body size, male display effort, and female display effort to each male differed by population or species. Display effort was square-root transformed to meet assumptions for normality, and we included the trial name as a random effect because the behavior of one fly may impact the behavior of others in a given trial.

All four trial types included one *R. juglandis* female and at least one *R. juglandis* male from the focal population, so we tested whether the behavior of individuals from the same population differed across the trial types. We first ran a linear model with display effort to the female (from the male of the same *R. juglandis* population) as the outcome variable and trial type as the sole predictor variable. Then, we ran a model with the same structure but with display effort to the male (from the female of the same *R. juglandis* population) as the outcome variable. In both models, display effort was square-root transformed to meet assumptions for normality.

#### Mate choice

To determine which of the assessed traits were relevant for mate choice, we ran a generalized linear model for each trial type with whether the male was chosen or not as the binomial outcome variable, and male size and male display effort to the female as the predictor variables. We included an interaction with either population or species for each predictor variable to evaluate if the impact of each trait on the mating outcome was population- or species-dependent. We added the trial name as a random effect to factor in having two males in each trial. To account for the importance of relative male to female traits, we performed one more model per trial type with each trait scaled to be relative to the female trait (i.e., male tibia minus female tibia and male display effort to female minus female display effort to each male).

## Results

### Sexual isolation

We evaluated how the extent of divergence correlates with the strength of isolation by measuring the strength of sexual isolation within and between species. Sexual isolation between the two geographically isolated populations of *R. juglandis* (*n* = 41 trials) was significantly different from random mating (SI = 0) and slightly non-assortative (SI = −0.22 ± 0.126 95% CI; Fig. 2). Sexual isolation between *R. juglandis* and *R. completa* (with an *R. juglandis* female and a male of each species, *n* = 8 trials) was moderately isolated with significantly more mating within species (SI = 0.5 ± 0.346; 95% CI; Fig. 2). Sexual isolation between *R. juglandis* and *R. suavis* (with an *R. juglandis* female and a male of each species, *n* = 14 trials) was completely assortative by species (SI = 1.0; Fig. 2).

**Figure 2.**
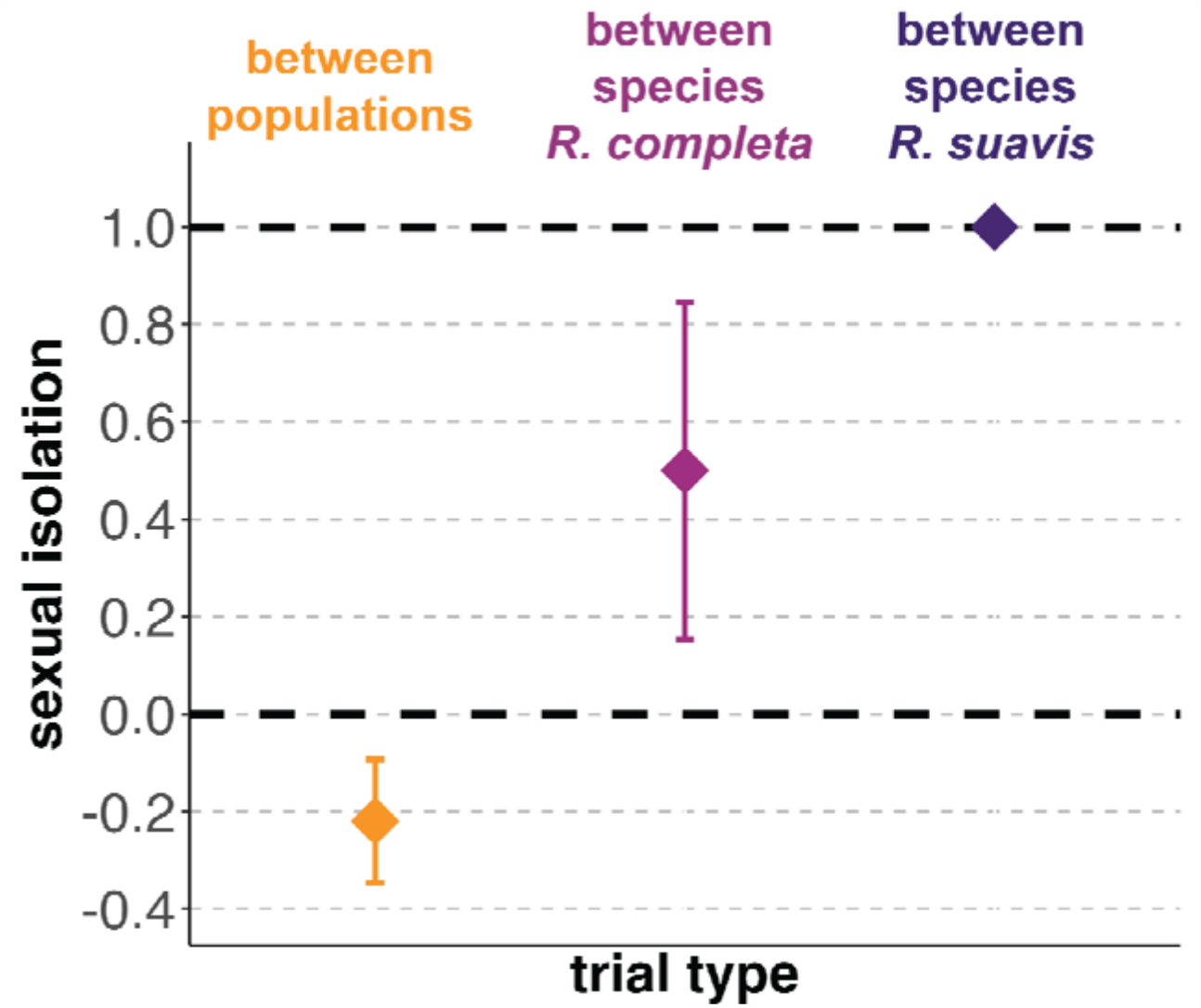
Sexual isolation scores of each trial type. Diamonds are point values and bars indicate 95% confidence intervals. The dashed line at 1.0 indicates complete sexual isolation (i.e., fully assortative mating), and the dashed line at 0.0 indicates random mating. Confidence intervals that do not overlap 0 are significantly different from expectations of random mating.

### Copulation success

We measured copulation success to test if females were less likely to mate when given the option of a male from a different population or species. Trial types differed significantly in the percentage of total trials that ended in successful copulations (*LR X^2^_3_* = 17.91, p = 0.0005; Fig 3). Copulation success for the trials in which all flies were from the same population was 87.5%, which was significantly higher than success between populations (72%; z = 3.31, p = 0.005; Fig 3) or between species (*R. completa*: 67%; z = 2.89, p = 0.020; *R. suavis*: 67%; z = 3.41, p = 0.004; Fig 3). Trial types did not differ in latency to copulation (avg: 7 ± 0.75 min; F_3_ = 0.96, p = 0.415) or copulation duration (avg: 20 ± 0.79 min; F_3_ = 0.96, p = 0.415).

**Figure 3.**
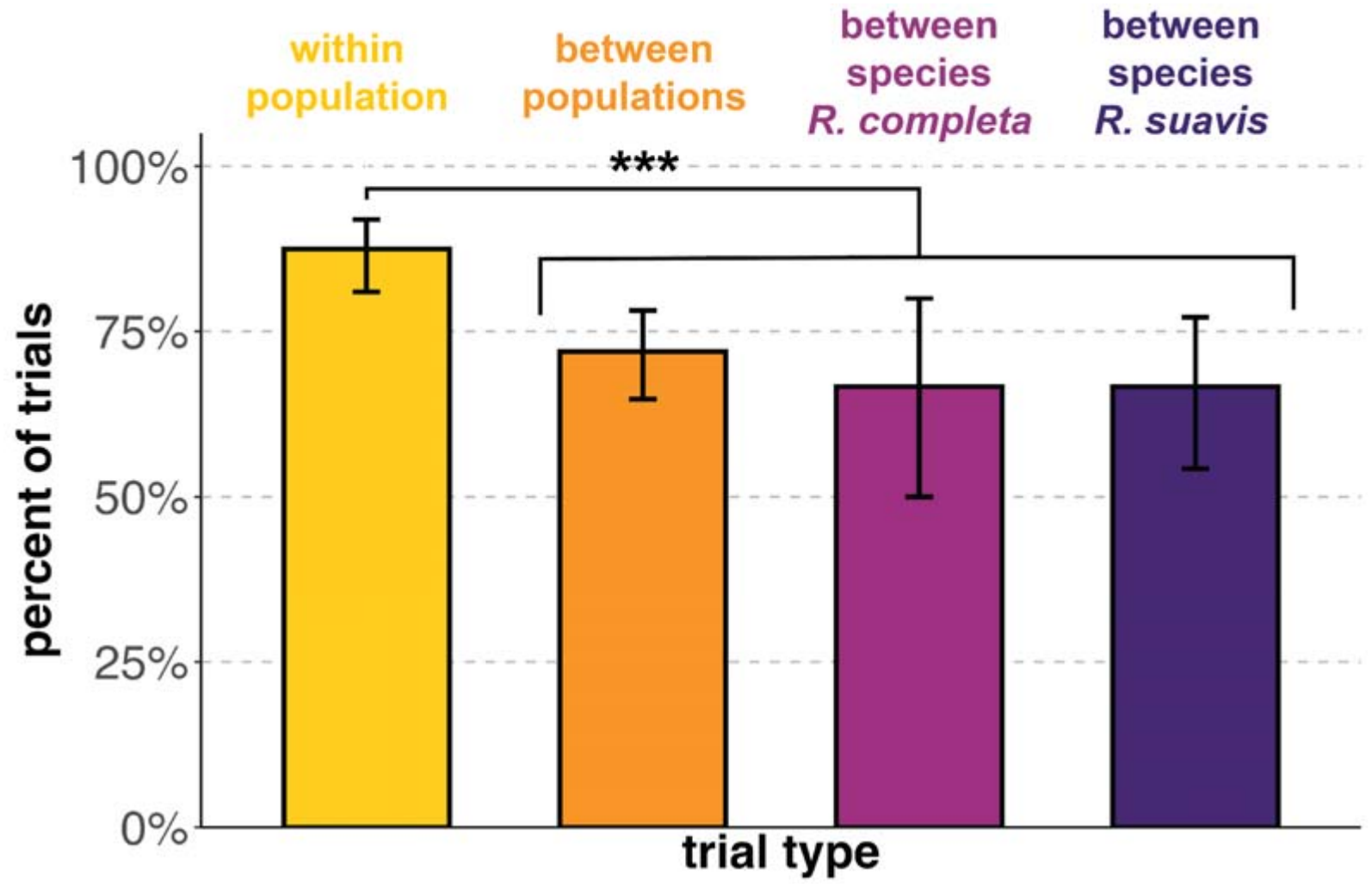
Copulation success between the four trial types. Bars with 95% confidence intervals indicate the proportion of trials that ended in successful copulation versus no copulation. Asterisks refer to significant differences in copulation success among trial types (*** = p < 0.001).

### Trait variation

To assess whether trait differences increase in more diverged pairings, we measured variation in male body size, male display effort, and female display effort between populations and species in each trial type. The geographically isolated populations of *R. juglandis* did not differ in male body size (F_1,73_ = 3.24, p = 0.076; Fig. 4) or male display effort (*X^2^*_1_ = 1.79, p = 0.180; Fig. 4). The female exhibited lower display effort to males of a different population versus males of their own population (*X^2^*_1_ = 4.89, p = 0.027; Fig. 4).

**Figure 4.**
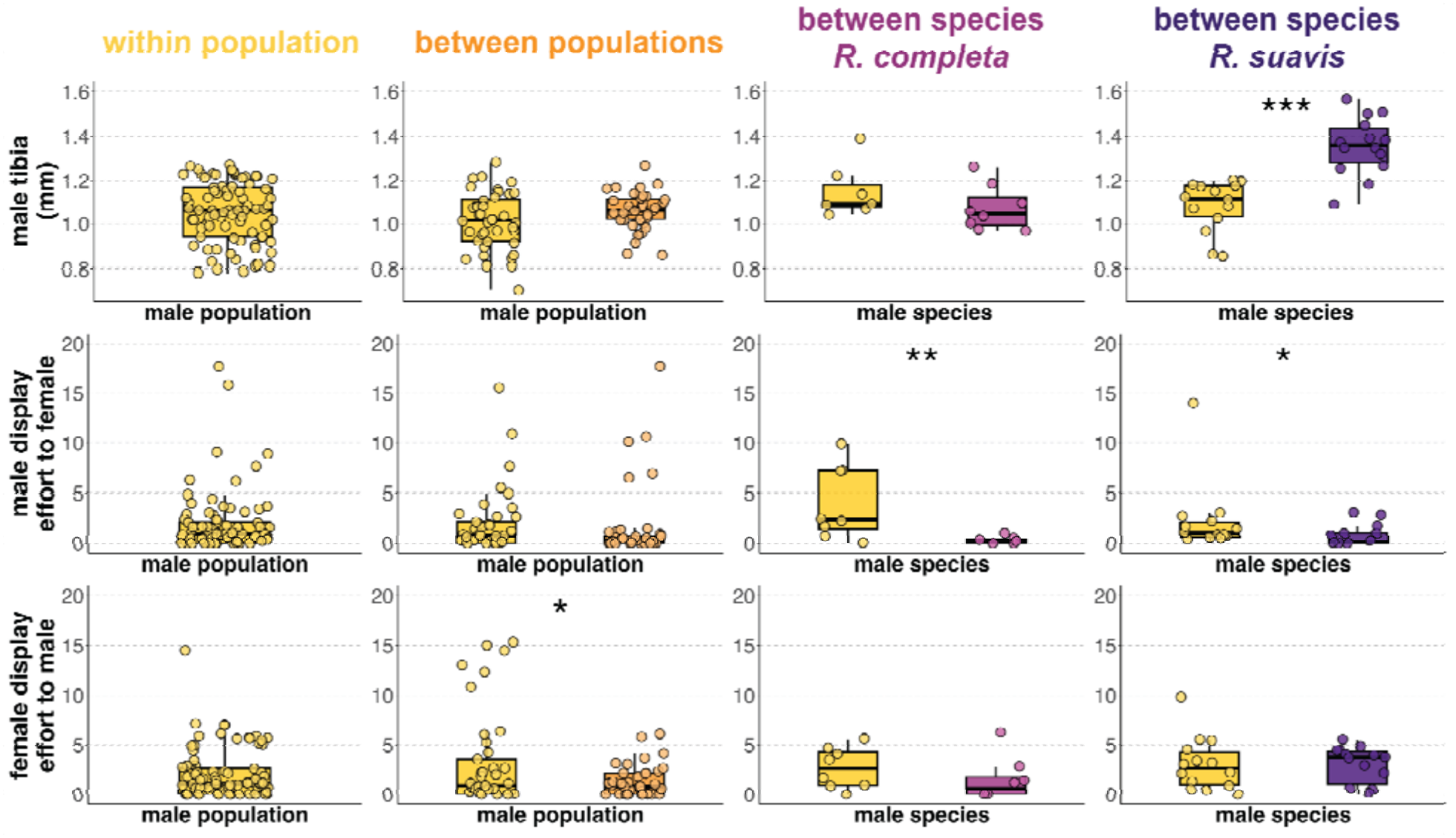
Boxplots of differences in body size (row 1), male display effort to the female (row 2), and female display effort to the males (row 3) between populations and species in each of the trial types (columns). Dots refer to individual flies. Colors identify the male population: the focal population of *R. juglandis* (yellow), the geographically isolated population of *R. juglandis* (orange), *R. completa* (magenta), and *R. suavis* (purple). Asterisks refer to significant differences between the trait values for the populations or species in the trial type (* = p < 0.05, ** = p < 0.01, *** = p < 0.001).

For the trials between species with *R. juglandis* and *R. completa*, male body size did not differ (F_1,13_ = 1.69, p = 0.216; Fig. 4). Male display effort towards the female fly differed significantly between species. *R. completa* males rarely performed the display compared to *R. juglandis* males (X^2^_1_ = 13.53, p = 0.0002; Fig. 4). The female did not differ in display effort between males of the two species (*X^2^*_1_ = 2.13, p = 0.145; Fig. 4).

Male body size was significantly different in the trials between *R. juglandis* and *R. suavis*. *R. suavis* male tibias were around 0.25mm larger than *R. juglandis* male tibias (F_1,26_ = 33.88, p < 0.001; Fig. 4). Male display effort towards the female fly also differed between species. *R. suavis* males performed the display much less than *R. juglandis* males in the same trials (*X^2^*_1_ = 4.55, p = 0.033; Fig, 4). The female did not differ in how much display effort was directed to males of different species (*X^2^*_1_ = 0.0006, p = 0.981; Fig. 4).

Across all four trial types, *R. juglandis* males did not differ in their display effort to the *R. juglandis* female regardless of the identity of the other male in the trial (F_4,180_ = 1.26, p = 0.288). Similarly, *R. juglandis* female display effort towards *R. juglandis* males did not vary across the trial types (F_4,180_ = 1.05, p = 0.384).

### Mate choice

To estimate traits relevant for intraspecific sexual selection and interspecific sexual isolation, we asked which traits were associated with mating outcomes in each of the trial types. For the trials in which all flies were from the same population, successful and unsuccessful males did not differ in body size (Table S1), but higher male display effort predicted successful mating (*X^2^*_1_ = 5.17, p = 0.023; Fig. 5). Neither body size nor male display effort were associated with mating outcomes in the trials between geographically isolated populations or between *R. juglandis* and *R. completa* (Table S1). In the trials between *R. juglandis* and *R. suavis*, however, body size was a significant predictor of mating outcome, with smaller males more likely to mate (*X^2^*_1_ = 5.14, p = 0.023; Fig. 5). Display effort did not differ between successful and unsuccessful males (Table S1).

**Figure 5.**
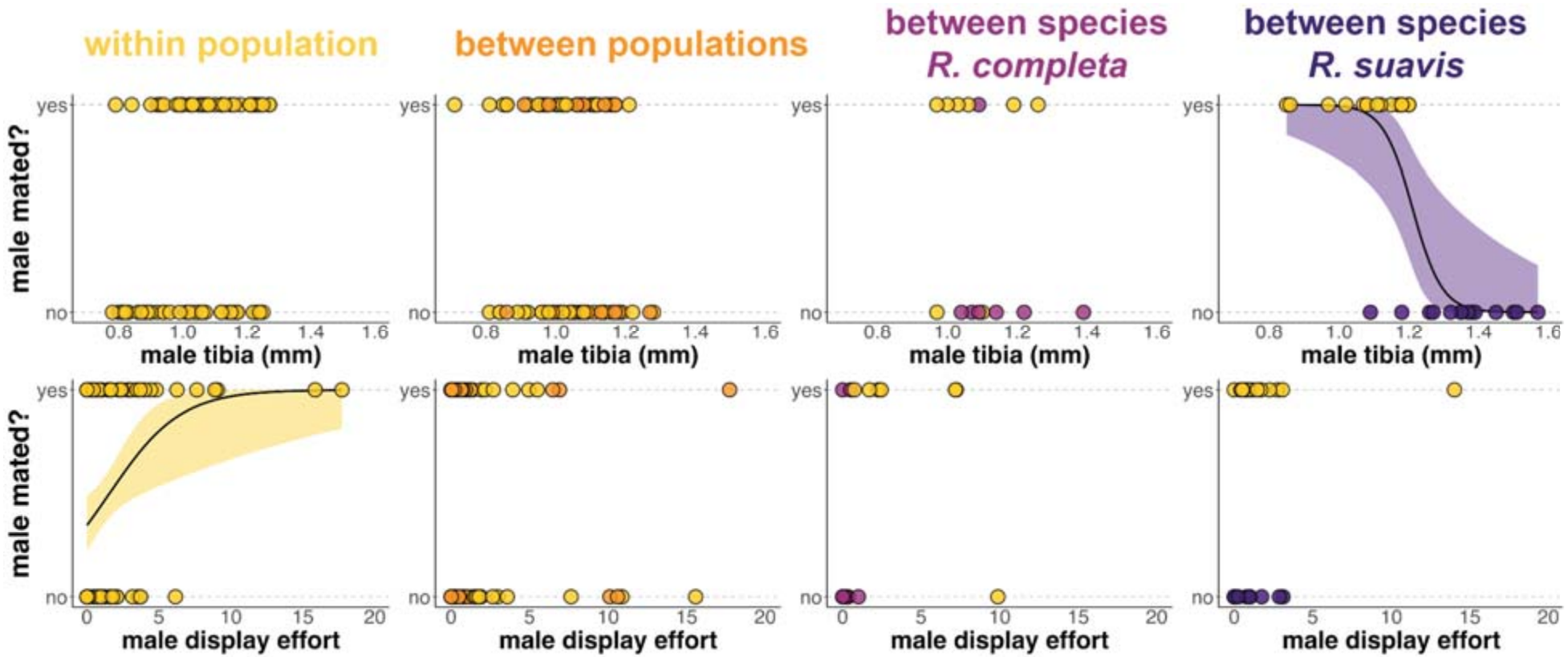
Binomial regression plots of male tibia and male display effort between males that successfully copulated and those that did not. Yellow, orange, magenta, and purple dots, respectively, refer to individual flies from the focal population of *R. juglandis*, the geographically isolated population of *R. juglandis*, the *R. completa* population, and the *R. suavis* population. Plots without a binomial regression line did not show statistical significance. Statistical model output can be found in Table S1.

In evaluating male traits relative to female traits, the differences between male and female body size significantly predicted mating outcomes in the trials between *R. juglandis* and *R. suavis*, with successful matings from males the same size or smaller than females (*X^2^*_1_ = 6.86, p = 0.009; Fig. S1). Size did not predict mating outcomes in the other three trial types and the difference in male and female display effort did not predict mating outcomes in any trial typess (Table S1). There was no significant interaction between traits and population or species in any of the models (Table S1).

## Discussion

We investigated patterns of sexual isolation between pairs of populations and species along a divergence continuum and evaluated whether trait differentiation explained mating decisions. The strength of sexual isolation increased from lowest to highest stages of divergence: geographically isolated populations of *R. juglandis* showed no assortative sexual isolation, a closely related species pair (*R. juglandis* and *R. completa*) had moderate sexual isolation, and a distantly related species pair (*R. juglandis* and *R. suavis*) exhibited complete sexual isolation. However, the connection between trait differentiation and mating outcomes did not correspond to the strength of sexual isolation. Instead, in only the most distantly related pair of species (*R. juglandis* and *R. suavis*), body size significantly differed between species and predicted mating outcomes.

Our results were consistent with the prediction that sexual isolation increases with more divergent population and species pairings, suggesting that sexual isolation has accumulated gradually over time (Coyne & Orr, 1989, 2004; Merrill *et al*., 2011) This pattern aligns with other studies of the strength of sexual isolation along the speciation continuum in *Heliconius* butterflies (Mérot *et al*., 2017), three-spined sticklebacks (Lackey & Boughman, 2017), and darters (Mendelson, 2003), along with previous research on sexual isolation in walnut-infesting *Rhagoletis*. In the most recently formed clade, which includes *R. completa*, *R. zoqui*, and *R. ramosae*, there was low sexual isolation (Tadeo et al., 2013, 2018; Tadeo & Rull, 2021) or none at all (Rull et al., 2012). *Rhagoletis suavis*, *R. juglandis*, and *R. boycei* show deep splits between clades and, as such, any pairing that includes one of these species showed moderate to high sexual isolation (this study; Glover, 2018). However, in the total accumulation of barriers to reproduction, sexual isolation can play a relatively smaller role especially when other isolating mechanisms limit gene flow before mating can even occur (Dopman *et al*., 2010; Sobel & Chen, 2014; Lackey & Boughman, 2017; Stankowski & Ravinet, 2021; Lackey *et al*., 2023). In walnut-infesting *Rhagoletis*, species are typically geographically isolated from one another, and there is evidence of allochronic isolation between both distantly and closely related species as well (Glover, 2018; Tadeo *et al*., 2018; Tadeo & Rull, 2021).

If sexual isolation is driven by divergent sexual selection, increased isolation should be accompanied by increased divergence in mating traits (West-Eberhard, 1983; Lande & Kirkpatrick, 1988; Panhuis *et al*., 2001), such as with color differentiation in cichlid fish (Seehausen, 2001) and signal frequency in treehoppers (Rodríguez *et al*., 2006). When divergent sexual selection does not contribute to isolation, sexual traits should remain similar between populations unless other selective pressures cause them to diverge (Funk, 1998; Nosil *et al*., 2002; McNett & Cocroft, 2008; Safran *et al*., 2013). In one example with wolf spiders, courtship effort explained mating success but did not differ between reproductively isolated species. Conversely, morphology and leg-waving behavior differed between species but were not sexually selected, implicating that another evolutionary process may explain trait divergence (Watts *et al*., 2019). Here, we see wing display effort was sexually selected within the focal *R. juglandis* population, but it did not explain the strength of sexual isolation among population and species pairings and the extent of differences between populations or species in display effort was minimal. Body size, on the other hand, was not sexually selected within *R. juglandis* but did explain mating outcomes when divergence and trait differentiation were high. Rather than scaling gradually with trait divergence, sexual isolation may only arise once traits and preference cross a threshold of differentiation (i.e., several standard deviations apart in magnitude; Boughman, 2001; Conde-Padín *et al*., 2008; Kozak *et al*., 2009; Bolnick & Kirkpatrick, 2012; Rodríguez *et al*., 2013; Shizuka & Hudson, 2020) Alternatively, natural selection may explain trait divergence (Rundle & Nosil, 2005; Safran *et al*., 2013; de Carvalho *et al*., 2025). In *Rhagoletis*, the wing pattern and amount of pigmentation differs between species and may have evolved for thermoregulation (Headrick & Goeden, 1994; Hodkinson, 2005). Additionally, host plant ecology likely shapes morphological differences: *R. suavis* developed in a much larger host fruit (*J. nigra*) than *R. juglandis* (*J. major*), which may impact adult body size (Bush, 1966; Papaj, 2005).

Testing whether sexual selection contributes to sexual isolation requires a clear understanding of the traits mediating mate choice (Dopman *et al*., 2010; Hohenlohe & Arnold, 2010; Merrill *et al*., 2011; Safran *et al*., 2013). Certain mating-related traits, such as those that facilitate species recognition, may be especially suited for understanding sexual isolation (Wiernasz & Kingsolver, 1992; Ritchie, 2007; Mendelson & Shaw, 2012). In *Rhagoletis*, a comprehensive understanding of mating traits is still in early stages. Previous and ongoing work shed light on *Rhagoletisi* courtship behavior—high wing display effort is sexually selected and both males and females perform the display (Anner *et al*., 2026b; c)—yet there is much that remains uncertain. In trials where the two males of different species were similar in size, females were still more likely to mate with conspecific males, suggesting that additional traits beyond body size are involved in mating decisions, such as an airborne- or substrate-borne song or cuticular hydrocarbons. Indeed, both acoustic and chemical traits have been proposed as potential sexual signals in *Rhagoletis* (Alonso-Pimentel *et al*., 2000; Hood *et al*., 2022) and multimodal signaling is the norm, rather than the exception (Higham & Hebets, 2013; Mitoyen *et al*., 2019). Rather than body size differences driving isolation between species, body size may be correlated with a different sexually selected trait that differs between species or another trait may be responsible for isolation (McKinnon *et al*., 2004; Friesen *et al*., 2017; Stroud *et al*., 2023). Building on our findings, future work should quantify sexual selection across trait modalities and in additional *Rhagoletis* species to clarify when selection within species translates to sexual isolation.

Together, this work illustrates how sexual selection can be decoupled from sexual isolation: display effort drives conspecific mating success without predicting isolation, whereas trait divergence translates into sexual isolation only when exceeding certain morphological thresholds. Contrary to classic expectations, intraspecific sexual selection does not automatically scale up to produce sexual isolation (West-Eberhard, 1983; Servedio & Boughman, 2017). Ultimately, resolving how sexual isolation evolves requires evaluating sexual selection alongside trait differentiation across the divergence continuum to clarify the conditions under which within-population mating preferences translate into isolation between species.

## Availability of Data and Materials

Data, R code files, and machine learning data processing scripts can be found on Zenodo: doi.org/10.5281/zenodo.24353042

## Acknowledgements

We would like to thank the undergraduate researchers who assisted with animal care and preparing for trials: Myia Alizadeh, Miles Lanham, Naomi Frese, Brooke Cole, and Marlee Mincher. We thank Jeffery Feder and Andrew Lupinski at the University of Notre Dame for providing *R. completa* and *R. suavis* pupae. We also thank the American Museum of Natural History Southwestern Research Station and Coronado National Forest for granting us permission to collect walnuts. We thank Aysha Tapp-Ross and Christopher Ross for 3D printing the mating arenas. We also thank Talmo Pereira for troubleshooting with SLEAP, Jacopo Razzauti for assistance with FERAL, and Simon Nilsson for help with an additional machine learning program, SimBA, that was not ultimately used.

Claude (Sonnet 5.5) was used in the generation of code for processing machine learning data and troubleshooting data visualization. All analytical decisions were specified by the lead author, and these tools were not used to generate data, conduct analyses, or produce results. All AI-generated suggestions were thoroughly reviewed, revised as needed, and approved by the lead author to ensure accuracy and maintain the integrity of the scientific content.

