## Supplemental Information for "Evaluating behavioral and morphological predictors of sexual isolation across a divergence continuum of walnut-infesting Rhagoletis flies"

***Supporting Information***

**Table S1** Model results for mating outcomes in the four trial types. Significant p-values are bolded.

^interaction with species was not modeled because mating was fully assortative

| **trial type and trait name** | **parameter** | **chisq** | **df** | **p** |
| --- | --- | --- | --- | --- |
| trial type: **within-population mating outcome**  trait type: absolute | male tibia | 3.18 | 1 | 0.074 |
|  | male display effort to female | 5.17 | 1 | **0.023** |
| trial type: **between population mating outcome**  trait type: absolute | male tibia | 1.68 | 1 | 0.195 |
|  | male display effort to female | 0.11 | 1 | 0.745 |
|  | population | 2.74 | 1 | 0.098 |
|  | male tibia * population | 0.08 | 1 | 0.778 |
|  | male display effort to female * population | 0.43 | 1 | 0.512 |
| trial type: **between species *R. completa* mating outcome**  trait type: absolute | male tibia | 0.01 | 1 | 0.917 |
|  | male display effort to female | 0.09 | 1 | 0.764 |
|  | species | 1.87 | 1 | 0.171 |
|  | male tibia * species | 0.44 | 1 | 0.506 |
|  | male display effort to female * species | 0.00 | 1 | 0.999 |
| trial type: **between species *R. suavis* mating outcome^**  trait type: absolute | male tibia | 5.14 | 1 | **0.023** |
|  | male display effort to female | 0.38 | 1 | 0.540 |
| trial type: **within-population mating outcome**  trait type: relative | male tibia - female tibia | 2.42 | 1 | 0.119 |
|  | male display effort to female - female display effort to male | 2.49 | 1 | 0.114 |
| trial type: **between population mating outcome**  trait type: relative | male tibia - female tibia | 0.22 | 1 | 0.642 |
|  | male display effort to female - female display effort to male | 0.13 | 1 | 0.191 |
|  | population | 1.72 | 1 | 0.722 |
|  | male tibia - female tibia * population | 0.01 | 1 | 0.981 |
|  | male display effort to female - female display effort to male * population | 1.02 | 1 | 0.313 |
| trial type: **between species *R. completa* mating outcome**  trait type: relative | male tibia - female tibia | 0.00 | 1 | 0.999 |
|  | male display effort to female - female display effort to male | 0.00 | 1 | 0.999 |
|  | species | 0.00 | 1 | 0.999 |
|  | male tibia - female tibia * population | 0.00 | 1 | 0.999 |
|  | male display effort to female - female display effort to male * population | 0.38 | 1 | 0.541 |
| trial type: **between species *R. suavis* mating outcome^**  trait type: relative | male tibia - female tibia | 6.86 | 1 | **0.009** |
|  | male display effort to female - female display effort to male | 0.29 | 1 | 0.592 |

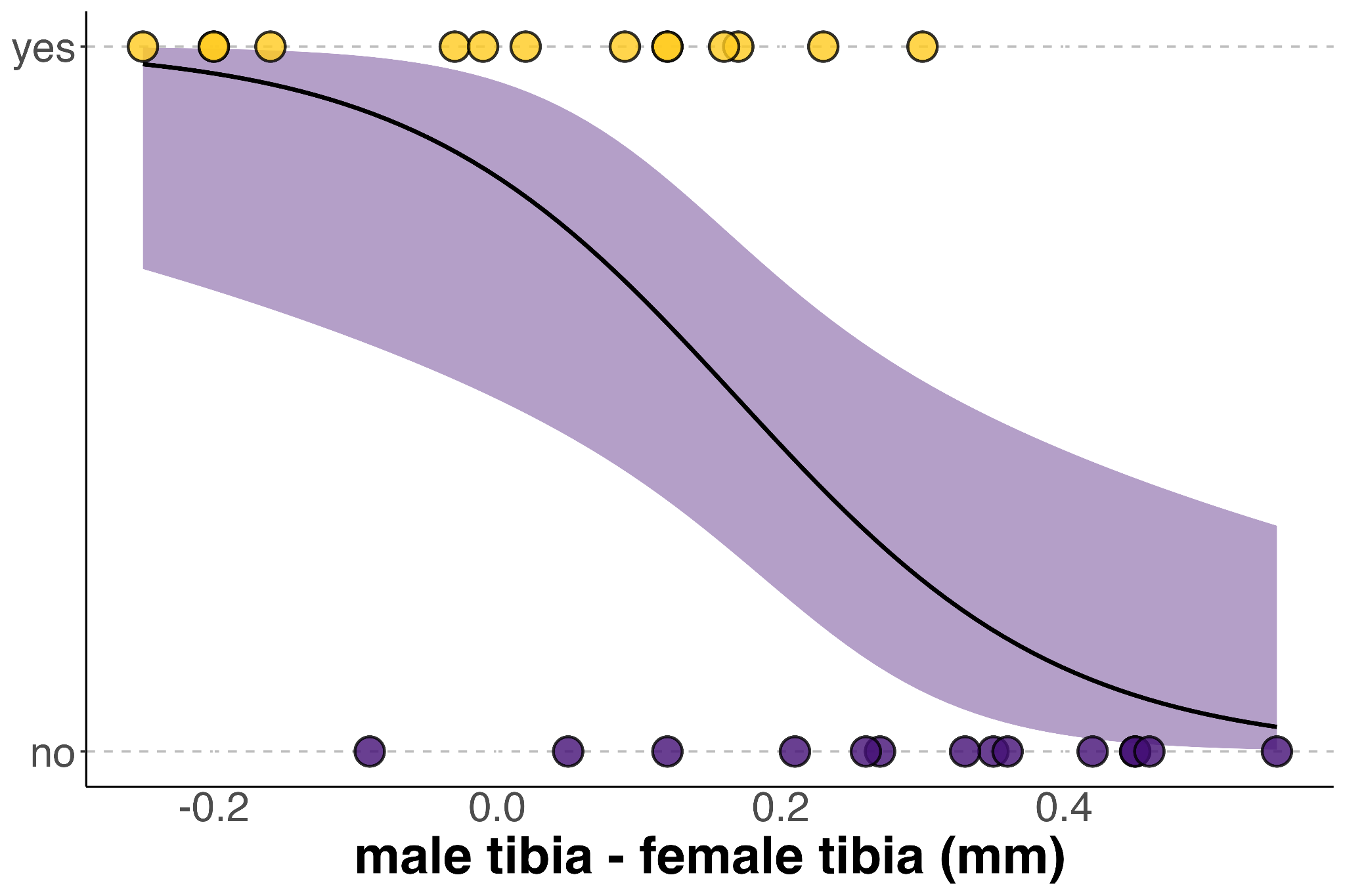

**Figure S1:** Binomial regression plots of male tibia minus female tibia between males that successfully copulated and those that did not. Yellow and purple dots, respectively, refer to individual flies from the focal population of *R. juglandis* and the *R. suavis* population. Statistical model output can be found in Table S1.

Alt text: Figure comparing how relative male to female body size differed between the male that mated and the male that didn’t across the four trial types.

**Supplementary Material 1** Full configuration parameters for SLEAP models.

**Supplementary Material 2** Full configuration parameters for FERAL model.

**Supplementary Material 3** Representative 30-second video of a mating trial with added annotated wing-display bouts among three flies (blue, red, and yellow which refer to the tracking ID color in SLEAP). In this video (Choice_225), all flies are from the focal *R. juglandis* population. The female is denoted in blue and the male that successfully copulates is yellow. Arrows indicate each fly's direction, with accompanying lines illustrating the ±45° angular threshold. When the line connecting two flies is green, this indicates a directed wing display. Otherwise, it is an undirected wing display. The lower panel displays the angle between the displaying fly's heading direction and the position of each other fly over time. Shaded regions indicate the duration of annotated wing-display bouts, with colors corresponding to individual flies.
