## Supplementary material for "Evaluating behavioral and morphological predictors of sexual isolation across a divergence continuum of walnut-infesting Rhagoletis flies": SuppMat2.yaml

```
# Recommended config for the re-run (fixes the "collapses to other" + 19h runtime).
# Based on feral/default_config.yaml. Only the marked lines changed from Sophia's run.

run_name: 20260611_sca

# W&B logging. train-config only logs if this block exists (else it runs "disabled").
# This is the same shared community account the "open" option uses — your run shows up
# at wandb.ai/sposiboh/feral_public, exactly like giant_fluid_peacock did.
wandb:
  entity: sposiboh
  project: feral_public
  key: dde17687b4b84ba8171dfede64d865243be41a0e

backbone: vjepa2_vitl_diving48      # unchanged (paper backbone). Optional speedup: vjepa2_1_vitb_384 (then set resize_to: 384)
predict_per_item: 64

model:
  fc_drop_rate: 0.5
  class_weights: inv_freq_sqrt
  freeze_encoder_layers: 12

data:
  prefix: /content/drive/MyDrive/FERAL_SCA/training_videos_reencoded
  label_json: /content/drive/MyDrive/FERAL_SCA/20260611_feral_behavioral_labels_fixed.json   # CHANGED: grouped+stratified split, mount dropped
  chunk_length: 64
  chunk_shift: 64                   # CHANGED was 32 -> halves chunk count (less overlap)
  chunk_step: 2                     # CHANGED was 1  -> samples ~30fps from the 60fps video, ~halves work, no real signal loss
  resize_to: 256
  resize_style: square
  do_aa: true
  part_sample: 0.3                  # CHANGED was 1.0 -> keep ~30% of TRAIN chunks (background subsampling, see below)
  subsample_keep_rare_threshold: 0.5  # CHANGED was null -> any class <50% freq (i.e. every behavior) is "rare":
                                      #   ALL chunks containing a behavior are kept, only pure-"other" chunks get dropped.
                                      #   This is the fix for the collapse-to-other. Together with part_sample it also speeds training up.
                                      #   NOTE: if it asserts "Found N rare chunks, more than expected total", raise part_sample (e.g. 0.5).

training:
  epochs: 10
  train_bs: 4
  val_bs: 8
  num_workers: 4
  part_warmup: 0.2
  lr: 4.0e-5
  weight_decay: 0.1
  label_smoothing: 0.1
  compile: true
  patience: null

mixup_alpha: 0.8
ema_decay: 0.999
seed: 0
device: "cuda"
starting_checkpoint: null
max_batches: null
multilabel_threshold: 0.6 #v3 changed from 0.8
```
